# Transcriptomic and functional changes of cerebral arteries in rats with carotid artery stenosis: the beneficial effect of voluntary wheel exercise

**DOI:** 10.64898/2026.12.11.773190

**Authors:** Anna A. Borzykh, Arina A. Druzhinina, Ilya V. Kuzmin, Kirill A. Bogotskoy, Marta G. Pechkova, Dina K. Gaynullina, Vladimir S. Popov, Pavel A. Makhnovskii, Olga S. Tarasova

**Author notes:** Correspondence: Olga S. Tarasova. Anna A. Borzykh and Arina A. Druzhinina have contributed equally to this work.

## Abstract

**Purpose:** Carotid stenosis (CS) impairs cerebral blood flow control, which can be prevented by physical exercise, but molecular mechanisms of these effects are poorly understood. Here we compared the effects of CS on middle cerebral artery (MCA) transcriptome in sedentary and pre-exercised rats.

**Methods:** We used three groups of male Wistar rats: sedentary sham-operated (SED-SO), sedentary with CS (SED-CS) and CS after 4 weeks of voluntary wheel running (VWR-CS). In CS rats, both common carotid arteries were narrowed by clips (70% to 80% blood flow reduction) 2 days before MCA sampling for bulk RNA-sequencing and identification of the differentially expressed genes (DEG, TPM > 1, |FC| > 1.25, *P*_*adj*_ ≤ 0.01) followed by functional enrichment analysis. To confirm RNA-seq findings, MCAs were studied by wire myography.

**Results:** We identified 126 DEG in SED-CS vs. SED-SO, 89 DEG in VWR-CS vs. SED-CS, and only one DEG in VWR-CS vs. SED-SO. CS upregulated genes associated with extracellular matrix remodeling in both sedentary and pre-exercised rats. However, VWR prevented the transcriptomic changes associated with maintenance of SMC contractile phenotype and organization of their cytoskeleton, stretch-dependent extracellular matrix/integrins/cytoskeleton signaling and Ca^2+^ sequestration in the sarcoplasmic reticulum. In accordance with upregulation of endothelin-1 (*Edn1*) and its type A receptor (*Ednra*) genes, MCA contractile responses to endothelin-1 were increased in CS compared to SO rats, which was eliminated by ET_A_ (BQ123) but not by ET_B_ (BQ788) receptor antagonist.

**Conclusion:** CS-induced complex transcriptomic changed in cerebral arteries, and VWR ameliorated most of them. The results point to the molecular mechanisms triggering the impairment in cerebral blood flow control in brain hypoperfusion and explore the beneficial effect of physical pre-exercise.

## 1. Introduction

Stenotic cerebral arterial disease (carotid stenosis, CS), mainly due to atherosclerotic plaque formation, has high incidence in elderly people [1] and poses the risk for acute ischemic stroke, accounting for up to 20% of cases [2]. Severe CS is associated with chronic reduction of cerebral blood flow (CBF) and cognitive decline [3,4]. A particularly dangerous condition is acute bilateral internal carotid artery occlusion, which can occur because of atherosclerotic plaque instability/rupture and atherothrombosis [5,6].

Notably, asymptomatic CS, which is not accompanied by ischemic events, also may contribute to progressive disturbance of cerebrovascular homeostasis and cognitive impairment [7,8]. Therefore, the degree of anatomical carotid narrowing does not reliably reflect the adequacy of CBF [9]. The presence and effectiveness of collateral circulation [10] and/or personal quality of cerebrovascular control [7,11] may maintain near-normal level of regional CBF even in severe CS. However, such compensation is not complete; regulation of cerebrovascular tone in such patients is still impaired, leading to progressive brain damage and cognitive deficit [9,12].

Autoregulation is a key mechanism maintaining CBF despite fluctuations in systemic arterial pressure. In patients with CS cerebral autoregulation is impaired [11,12], and the degree of impairment correlates with the severity of CS [13]. Our previous studies have shown that autoregulation of blood flow in the middle cerebral artery (MCA) branches may be impaired already within two days after bilateral CS induction [14,15], preceding the development of structural changes of brain vasculature and neurodegeneration [16,17]. However, the molecular mechanisms underlying such early functional changes of cerebral arteries are poorly understood. Most studies used chronic CS model to explore the mechanisms of vascular alterations that develop within weeks to months after carotid narrowing [18–22]. Studying the early molecular changes in the vascular wall cells would explore the mechanisms triggering the cascade of vascular disorders in the brain during its chronic hypoperfusion.

Aerobic exercise is a powerful tool for the prevention and correction of various cardiovascular disorders [23]. The neuroprotective effect of regular physical exercise has been shown in human vascular dementia and Alzheimer’s disease [24,25]. In rats, several-week treadmill running [26–28] or voluntary wheel running (VWR) [29–32] prevented CS-induced disturbances in cerebral neurotransmitter metabolism and neuronal plasticity.

Importantly, neuroprotective effect of physical activity was shown to be associated with improved CBF control. Four-week treadmill exercise therapy facilitated the restoration of CBF in mice during 4 weeks after carotid artery occlusion and also improved cognitive function, muscular strength and loss of white matter [33]. Prior treadmill running was also beneficial for ameliorating hypoperfusion of parietal brain cortex after focal ischemia/reperfusion episode induced by MCA occlusion [34]. According to our recent study, 4-week VWR greatly protected CBF autoregulation from the impairment by CS in rats and also suppressed the development of oxidative stress in parietal cortex [15]. However, molecular mechanisms of such exercise-induced vasoprotection have not been comprehensively studied.

In this study, we employed a whole-genome RNA sequencing of arteries from carotid vascular bed to comprehensively explore the molecular mechanisms of vascular dysfunction in CS and the vasoprotective effects of physical exercise. We replicated the design of our in-vivo functional studies [15], to obtain arterial samples for further analysis. Notably, proximal brain arteries contribute substantially to the control of cerebral vascular resistance during blood pressure (BP) alterations [35,36]. Therefore, the aim of this study was to compare the effects of two-day bilateral CS on MCA transcriptome in rats after four weeks of VWR and sedentary rats, as well as to validate some of the observed transcriptomic changes at functional level by examining MCA responses in vitro.

## 2. Materials and Methods

### 2.1. Animals and design of the study

#### 2.1.1. Animals

All experimental procedures in this study complied with the European Convention on the protection of animals used for scientific purposes (Convention ETS 123). They were approved by the Biomedical Ethics Committees of the Institute of Biomedical Problems (protocol N. 648, 28.09. 2023) and Lomonosov Moscow State University (application N. 187-a, 24.10.2024).

Male Wistar rats were obtained from the vivarium of the Institute of Biomedical Problems and then maintained in the Laboratory of Translational Medicine, Faculty of Basic Medicine. The rats were housed at the temperature 22-24°C on 12/12-h light/dark cycle and fed with normal rodent chow (Laboratorkorm, Moscow, Russia) *ad libitum*.

Two experimental series were performed. In the first one, we replicated the protocol from (Bogotskoy et al. 2025b), to study the effects of VWR and CS on transcriptome of cerebral arteries. Accordingly, at the age of 3 months (before 4-week VWR protocol) 18 rats were randomly assigned to the three groups of 6 in each group: sedentary sham-operated (SO) group (SED-SO), sedentary CS group (SED-CS), and the group in which surgery for CS was performed after VWR (VWR-CS). The second series (validation of sequencing data using wire myography) involved two separate rat groups (SO and CS, of 14 in each group), the age of which was 4 months, matching rat age by the end of VWR protocol in the first series. In both series, the samples of cerebral arteries were obtained on the second post-surgery day.

#### 2.1.2 Voluntary wheel running

VWR was done using our previously developed hardware and software complex ASPAM [15,37]. The experimental setup was a standard cage (580 x 375 x 200 mm) with a running wheel (diameter 32 cm, the width of the running surface 10 cm) mounted on one side of the cage cover. Using in-house developed software, the number of wheel half-turns in 5-s intervals and then the average running distance were calculated for each day of the VWR protocol [37].

After 1-week habituation, the animals were weighed and their systolic BP and heart rate were measured using tail-cuff photoplethysmography (Systola, Neurobotics, Russia) [38]. Then, the rats were randomized into three experimental groups. Each rat from VWR-CS group was housed in the setup cage with a rat from either SED-SO or SED-CS group; the remaining rats from SED-SO or SED-CS groups were placed in pairs in similar cages, but without a wheel. After 3-4 days of adaptation to the environment, the cage was separated by a mesh septum; as a result, the rat from VWR-CS group had permanent access to the running wheel, while the other rat had no access. Throughout the experiment, the rats interacted through the septum holes, which excluded their social isolation. The VWR period lasted for 4 weeks. The wheels were removed from the setups 24 hours before the surgery for CS, to exclude potential acute effects of exercise on transcriptome of cerebral arteries.

#### 2.1.3. Bilateral carotid artery stenosis surgery

The rats were anesthetized with a mixture of zoletil and xylazine (12 mg/kg for both, i.p.) and both common carotid arteries were gently exposed through ventral midline neck incision and narrowed with clamps made of silver ribbon (2 x 0.2 x 9 mm). Clamp gap was 0.17 mm for rats with body weight of 290-350 g and 0.2 mm for rats weighing more than 350 g. In our preliminary tests, application of such clamps reduced volumetric blood flow rate in common carotid artery by 70–80% compared to the pre-narrowing level (recording with a T106 flowmeter with a 1RB probe, Transonic Systems, USA). Sham-operated animals underwent identical procedures except clip application.

#### 2.1.4. Euthanasia, blood and tissue sampling

Rats were euthanized via CO_2_ inhalation and decapitation using a guillotine (Open Science Research and Production Complex, Russia) two days after the surgery. Serum was obtained by incubating trunk blood (20 minutes at room temperature, then 40 minutes at +4 °C) followed by centrifugation (1350 × g, 15 min) and stored at –20 °C. Serum biochemical parameters were determined using an automatic analyzer (A-25 Biosystems, Spain) with Hospitex Diagnostics (Russia) and Leadman (China) reagents.

The brain was rapidly isolated into ice-cooled (+4 °C) solution for vessel dissection containing (in mM): 145 NaCl, 4.5 KCl, 1.2 NaH_2_PO4, 1 MgSO_4_, 0.1 CaCl_2_, 0.025 EDTA, 5 HEPES, pH 7.4. For RNA sequencing, left and right MCAs and A1 segments of the anterior cerebral arteries were dissected under a binocular microscope (Leica EZ4 E, Leica Microsystems, Germany). For RNA sequencing, arterial samples were snap-frozen in liquid nitrogen and stored at –80 °C. For studying *in vitro* reactivity, both MCAs were isolated and transferred to wire myograph.

### 2.2. RNA sequencing

#### 2.2.1. RNA isolation and quality assessment

Arterial samples were lysed in 400 μL of RLT buffer (Qiagen, Netherlands) with 1% β-mercaptoethanol, using a plastic pestle and a cordless screwdriver, followed by incubating with Proteinase K (10 minutes at +55 °C). Total RNA was isolated using spin columns from the CleanRNA Standard kit (Evrogen, Russia). RNA concentration and integrity were assessed using a Qubit 4 fluorometer (ThermoFisher Scientific, USA) and capillary gel electrophoresis on a TapeStation system (Agilent Technologies, USA). The RIN values ranged from 5.9 to 8.0 (median: 7.1 [IQR: 6.7–7.9]). All samples were included in further analysis: according to (Schuierer et al. 2017; Reiman et al. 2017) RIN < 7 is acceptable for RNA-sequenced samples if library quality control is maintained.

#### 2.2.2. RNA sequencing library preparation

Strand-specific libraries were prepared using the NEBNext Ultra II Directional RNA Library Prep Kit for Illumina (New England Biolabs, USA) with 668 [IQR: 436 – 874] ng of total RNA. Poly(A)-mRNA was isolated using the NEBNext Poly(A) mRNA Magnetic Isolation Module (New England Biolabs, USA) with oligo(dT)25-coated beads. After elution, mRNA was fragmented to ∼200 bp. Reverse transcription with random hexamer primers, dUTP-incorporating second-strand cDNA synthesis, end repair, adapter ligation, and dUTP-strand removal were performed according to the manufacturer’s protocol. Library amplification was performed using universal and indexing primers. Library purification at all stages was carried out using VAHTS DNA CleanBeads (Vazyme, China).

#### 2.2.3. Library validation and RNA sequencing

Library concentration and fragment size were measured using a Qubit 4 fluorometer and capillary gel electrophoresis using a TapeStation system. The libraries median concentration was 18.9 [IQR: 13.9 – 22.6] ng/μL, and the fragment size was 290 [IQR: 283 – 296] bp. Effective library concentrations were determined by quantitative PCR relative to a PhiX control library (PhiX Control v3, Illumina, USA). Libraries were diluted to 4 pM, pooled in equimolar ratios (6 per sequencing run; 2 from each group: SED-SO, SED-CS, VWR-CS, and sequenced on a NextSeq 500 system (Illumina, USA) in single-end mode (75 bp read length). The sequencing depth was ∼61.6 million reads per sample. The raw data were deposited in the NCBI GEO repository (accession number: GSE347209).

#### 2.2.4. Bioinformatics and statistical analysis of RNA sequencing data

The quality of sequencing was assessed using FastQC (v.0.11.5). After filtering with Trimmomatic (v.0.36), 1.02% of low-quality reads were removed. The remaining reads were mapped to the reference rat genome, *Rattus norvegicus* (mRatBN7.2, dated 12.06.2023). Counting of unique reads per gene exons was performed using the Rsubread package (R environment) with RefSeq annotation (GCF_015227675.2_mRatBN7.2). The overall proportion of mapped reads was 98.1%, of which 76.3% were uniquely aligned to exons.

Differentially expressed genes (DEG) were identified using the DESeq2 package (R environment). The statistical significance of changes was evaluated using the Wald test, followed by of p-value correction using the Benjamini-Hochberg method (*P*_adj_). To calculate expression levels in TPM (Transcripts Per Million), the kallisto tool (v.0.46.2) was used. DEG were defined as protein-coding genes meeting the following criteria: TPM >1, logarithmic fold change |log_2_FC| > 0.32193 ( > 1.25-fold change), and *P*_adj_ ≤ 0.01.

Transcriptomic profile comparisons were carried out for three pairs: SED-CS vs. SED-SO (effect of CS in SED rats), VWR-CS vs. SED-CS (effect of VWR in CS rats), and VWR-CS vs. SED-SO (the combined effect of CS and VWR). Based on z-score-normalized DEG expression, principal component analysis (PCA) was performed and a heatmap was generated (gplots package, R environment) with hierarchical clustering (Ward’s method, Spearman correlation).

Functional enrichment of DEG were assessed using the Gene Ontology (GO, biological process, cellular component, and molecular function categories) [39] and KEGG pathways database [40] with the DAVID tool v2025_2 [41,42]. Categories with *P*_adj_ <0.05 (Fisher’s exact test with Benjamini-Hochberg correction) were considered significant. All protein-coding genes in the samples with an expression level of TPM > 1 (13,388 mRNAs) were used as the background gene list.

### 2.3. Wire myography

On each of the experimental days, two segments (approximately 2-mm-long) were cut from left and right MCAs of two rats (from CS and SO groups) and mounted in 4-channel wire myograph system (model 620M, DMT, Denmark). The myograph chambers were filled with ‘working’ physiological salt solution containing (in mM): 120 NaCl, 26 NaHCO_3_, 4.5 KCl, 1.2 NaH_2_PO_4_, 1.0 MgSO_4_, 1.6 CaCl_2_, 5.5 D-glucose, 0.025 EDTA, 5 HEPES. Throughout the experiment, the solution was continuously bubbled with a gas mixture of 21% O_2_, 5% CO_2_, and 74% N_2_ to maintain pH 7.4, and the temperature was kept at 37°C. Isometric force was continuously sampled at 10 Hz using E14-140 analog-to-digital data converter (L-CARD, Russia) and PowerGraph 3.3 software (DISoft, Russia).

After 30-minutes warming period, the myograph chambers were filled by pre-warmed Ca^2+^-free solution (in mM: 120 NaCl, 26 NaHCO_3_, 4.5 KCl, 1.2 NaH_2_PO_4_, 1.0 MgSO_4_, 5.5 D-glucose, 0.1 EGTA, 5 HEPES, bubbling with 21% O_2_+5% CO_2_ +74% N_2_, pH 7.4), to completely relax arterial smooth muscle. Then the normalization procedure was performed [43]. The segments were stretched in 5 to 8 steps until the calculated transmural pressure slightly exceeded 100 mmHg and the distance between wires was set to 0.9 d_100_, where d_100_ is the inner diameter of fully relaxed vessel exposed to the transmural pressure of 100 mmHg. The Ca^2+^-free solution was replaced with ‘working’ solution, which allowed the development of stable basal tone during 20 to 30 minutes. Then the preparations were activated by sequential applications (separated by 20-min washouts) of (1) high potassium (60 mM, 5 min); (2) serotonin (0.1 µM), 3 min followed by addition of bradykinin (0.3 µM, 1.5 min), to assess endothelium integrity; (3) serotonin (1 µM, 3 min).

The main experimental protocol included two sequential cumulative concentration-response relationships (CRRs). At first, cumulative CRR to serotonin (1 nM – 3 µM) was recorded, with each concentration acting for 3 minutes. After washout, one arterial segment from each rat was incubated with a selective endothelin-1 (ET-1) receptor antagonist (BQ123 for ET_A_ receptors or BQ788 for ET_B_ receptors), while the contralateral segment was incubated with an equivalent volume of antagonist vehicle (DMSO). The concentrations of the antagonists (3 µM for both) were selected based on literature data for isolated cerebral arteries [44,45]. After 25 minutes incubation cumulative CRRs to ET-1 (0.01 – 30 nM) were obtained, with each concentration acting for 3 minutes.

All drugs were purchased from Sigma-Aldrich. Serotonin were dissolved in H_2_O, endothelin-1 and bradykinin – in 1% acetic acid. BQ123 and BQ788 were dissolved in DMSO, final concentration of DMSO in tissue bath was 0.1% (v/v).

#### 2.3.1. Data Analysis

Data processing was performed using PowerGraph 3.3 software (DI Soft, Russia). Wall tension values (*T*, mN/mm) were calculated from all recorded force value: *T* = *F* / 2l, where *F* is the force (mN) and *l* is the segment length (mm). Basal tone level was calculated as the difference between the average wall tension for the 1-minute interval before agonist application and wall tension level at fully relaxed state after normalization. The responses to different agonist concentrations were calculated as the increases in wall tension from the basal tone level. The area under the curve (AUC) was calculated for individual CRRs using GraphPad Prism 10.5.0 (GraphPad Software, USA). Bradykinin-induced relaxation was assessed as the decrease in wall tension in percent of the precontraction level.

### 2.4. Statistical Analysis

The data were statistically analyzed in GraphPad Prism 10.5.0 (GraphPad Software, USA). The normality of data distribution of the values was tested using the Shapiro–Wilk test. Depending on the type of data distribution, the data are presented as mean ± SD or as median and interquartile range. Accordingly, parametric or nonparametric criteria were used when comparing samples (detailed information is provided in the table footnotes and figure captions). The differences were considered statistically significant at *p* < 0.05; *n* is the number of rats per group.

## 3. Results

### 3.1 Animal gross physiological parameters and blood biochemistry

Before the voluntary wheel running protocol rats in all groups were comparable in body weight, systolic BP, and heart rate (Table 1). During 4-week VWR cycle, rat body weight increased similarly in the three groups (Fig. 1A, two-way ANOVA with Dunnett’s multiple comparisons, *p* > 0.05). Median running distance was approximately 1 km per day and did not demonstrate dynamics from week to week (Fig. 1B, Friedman test with Dunn’s multiple comparisons, *p* > 0.05). The total running distance for 4 weeks was 25.6 [IQR: 22.9 – 61.9] km.

**Table 1.** Body weight, hemodynamic indices and blood serum biochemical parameters in three experimental groups.

| Parameter | SED-SO (*n* = 6) | SED-CS (*n* = 6) | VWR-CS (*n* = 6) |
|---|---|---|---|
| *Before voluntary wheel running protocol* |  |  |  |
| Body weight (g) | 300 (275 – 320) | 287 (275 – 296) | 292 (277 – 302) |
| Systolic BP (mmHg) | 123 (119 – 133) | 129 (117 – 139) | 126 (106 – 132) |
| Heart rate (bpm) | 384 (378 – 406) | 370 (358 – 398) | 382 (364 – 401) |
| *After voluntary wheel running protocol* |  |  |  |
| Body weight on the day of surgery (g) | 375 (364 – 391) | 373 (369 – 388) | 383 (343 – 387) |
| Body weight before tissue sampling (g) | 363 (354 – 376) | 357 (350 – 374) | 369 (330 – 376) |
| Triglycerides (mmol/L) | 0.92 (0.85 – 1.14) | 0.93 (0.49 – 1.21) | 0.99 (0.72 – 1.39) |
| Total cholesterol (mmol/L) | 2.1 (2.0 – 2.7) | 2.4 (2.0 – 2.6) | 2.4 (2.3 – 2.6) |
| HDL-Cholesterol (mmol/L) | 1.45 (1.38 – 1.67) | 1.55 (1.35 – 1.70) | 1.71 (1.65 – 1.92) |
| LDL-Cholesterol (mmol/L) | 0.34 (0.28 – 0.43) | 0.38 (0.33 – 0.47) | 0.33 (0.29 – 0.41) |
| Urea (mmol/L) | 5.8 (5.5 – 6.0) | 5.5 (5.3 – 5.8) | 5.7 (5.2 – 6.2) |
| Creatinine (μmol/L) | 54.5 (46.8 – 57.9) | 54.2 (47.6 – 58.8) | 54.1 (48.9 – 55.4) |

Data are presented as median and interquartile range; *n*, number of rats per group. No statistically significant differences were observed between the groups (Kruskal–Wallis test followed by Dunn’s post hoc test)

**Fig 1.**
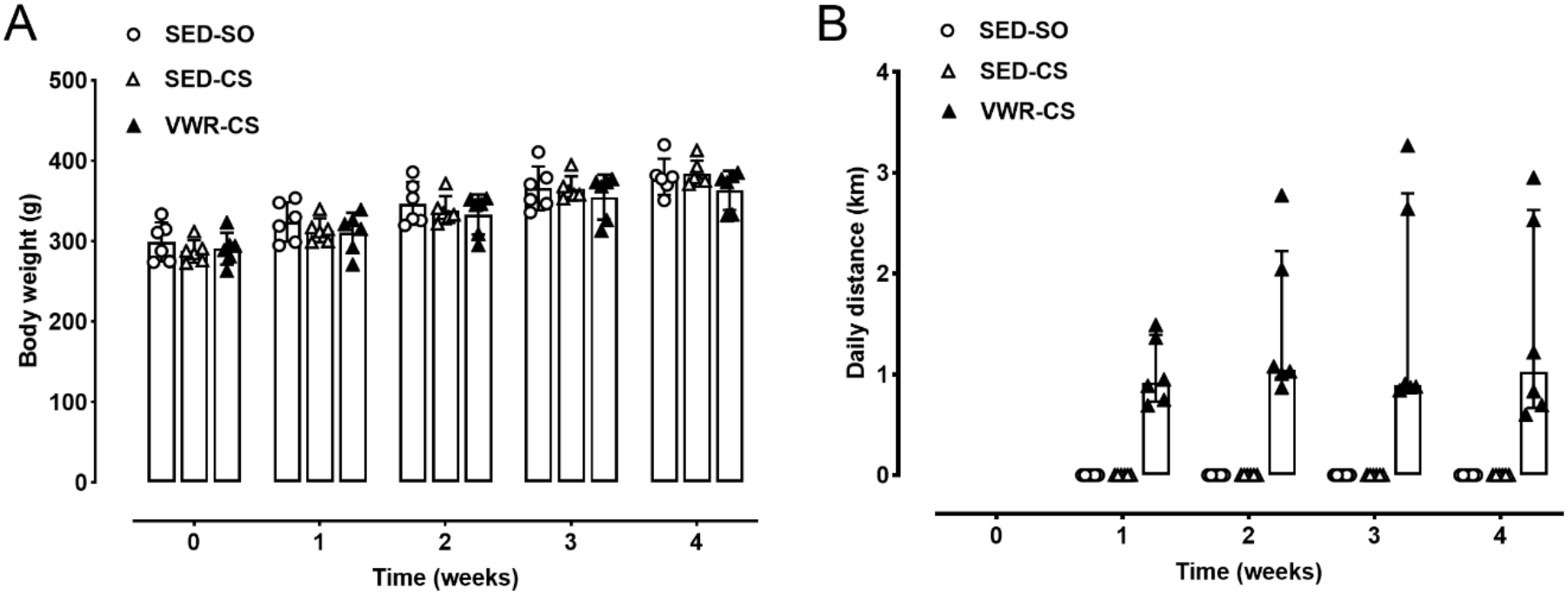
The dynamics of body weight (A) and daily running distance (B) during 4 weeks before surgery for CS or sham surgery. Values are mean and standard deviation in (A) and median and interquartile range in (B); each group consists of 6 rats

Two days after the surgery, body weight in all three groups was slightly lower than before the surgery, but no statistically significant differences were observed between the groups (Table 1). Blood biochemistry parameters (triglycerides, total cholesterol, high- and low-density lipoprotein cholesterol, urea and creatinine) did not differ between the three experimental groups (Table 1). Thus, neither VWR nor CS caused significant metabolic changes in the rats.

### 3.2. Transcriptomic analysis of cerebral arteries

To evaluate the overall relationships of the transcriptomic data, we first performed principal component analysis (Fig. 2A). The results demonstrated clear separation between the three groups, with samples from each group clustering tightly together, indicating group-specific gene expression profiles. The most evident group separation was observed along the principal component 1 (PC1, Fig. 2A): the samples from the SED-CS group formed a distinct cluster to the right, whereas the VWR-CS group shifted toward the SED-SO control.

**Fig 2.**
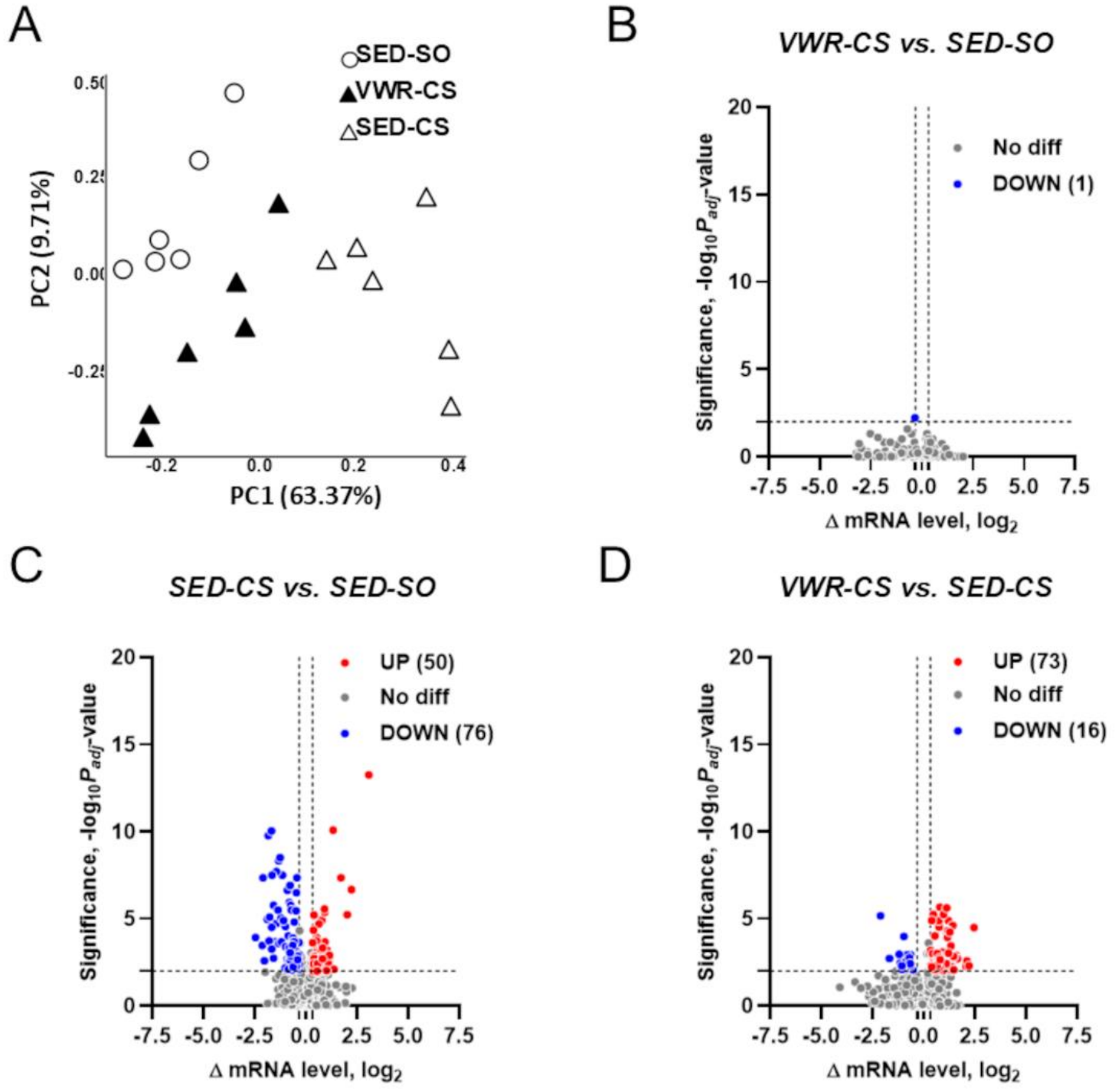
Prior VWR weakened transcriptomic response to CS in rat cerebral arteries. A: Principal component analysis (PCA) demonstrated clear separation of groups on principal component 1. B-D: Volcano plots illustrating differential expressions of protein-coding mRNAs in VWR-CS vs. SED-SO (B), in SED-CS vs. SED-SO (C) and in VWR-CS vs. SED-CS (D); number in parentheses indicates the number of mRNAs; raw data are presented in Supplementary Table S1 sheet 1

We next identified DEG that might contribute to the arterial alterations in CS and VWR. After removing low-expressed genes (TPM < 1), 13,388 protein-coding mRNAs were identified (Supplementary Table S1 sheet 1). Volcano plots revealed substantial transcriptomic alterations among the groups (Fig. 2B-D). Remarkably, arterial transcriptomic profile of the VWR-CS group remained nearly identical to the SED-SO group, with only one downregulated mRNA was identified (Fig. 2B). However, the SED-CS group demonstrated altered expression of 126 mRNAs compared to the SED-SO group (50 upregulated and 76 downregulated, Fig. 2C) and 89 mRNAs were differentially expressed in the VWR-CS group compared to the SED-CS group (73 upregulated and 16 downregulated, Fig. 2D). Therefore, prior VWR attenuated CS-induced changes in the transcriptome of cerebral arteries.

Further, DEG were hierarchically clustered to evaluate the regulatory patterns in the three groups, the heatmap of expression clusters is shown in Fig. 3A. Importantly, SED-CS group demonstrated contrasting gene expression pattern compared to the SED-SO (clustering, Fig. 3A), whereas the transcriptomic profile in the VWR-CS group was similar to that of SED-SO group (Fig. 3A). An analysis of the overlap between the sets of DEG responding to CS and those modulated by prior VWR showed an absence of unidirectional changes (Fig. 3B). Notably, all 61 mRNAs, the expression of which was affected by both CS and VWR demonstrated strictly opposite changes: 10 mRNAs upregulated by CS were suppressed by VWR, whereas 51 mRNAs downregulated by CS showed elevated expression in the VWR-CS group (Fig. 3C).

**Fig 3.**
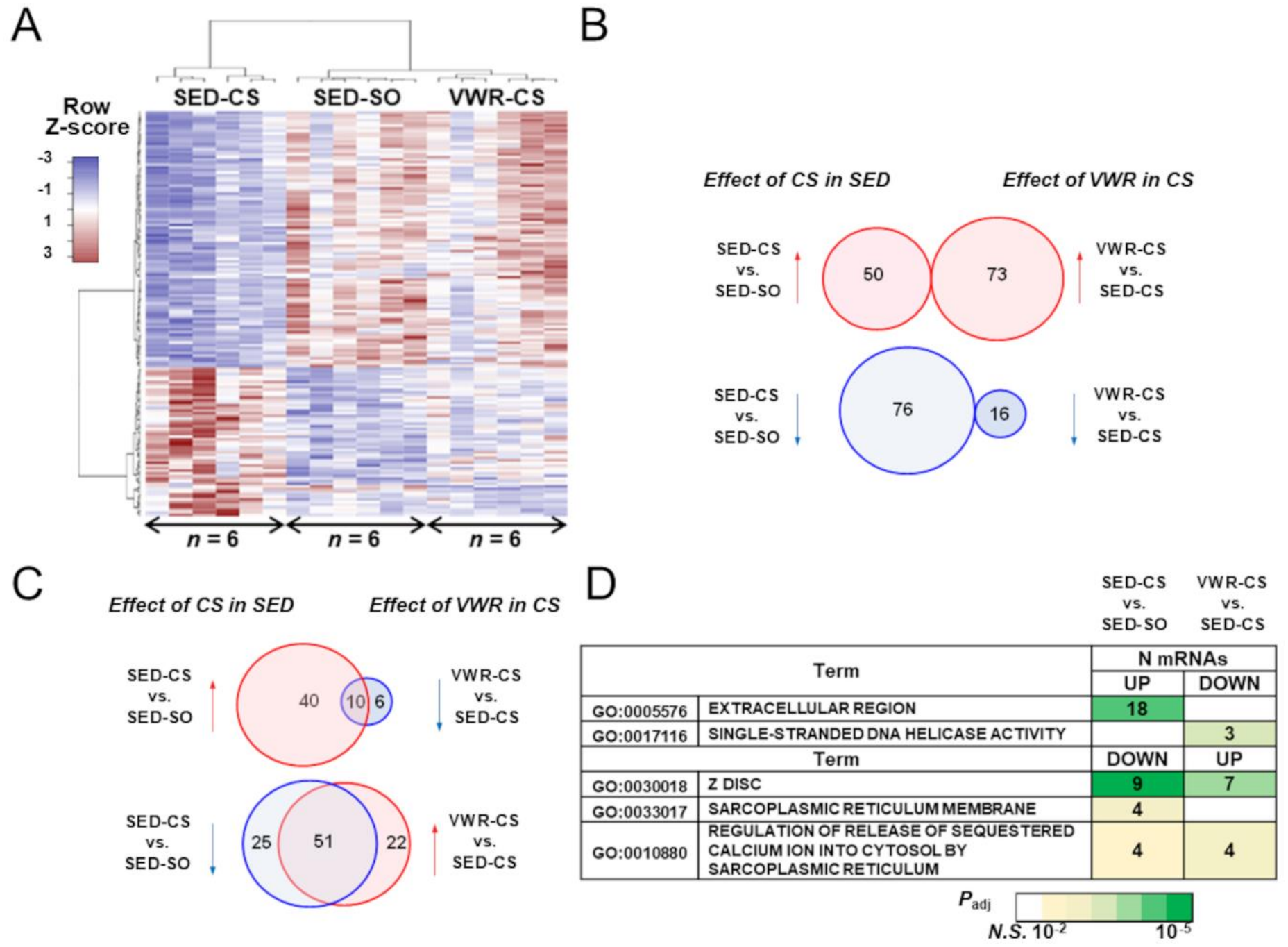
In general, opposite patterns of gene expression were induced by CS in sedentary and VWR rats. A: Heatmap visualization of mRNA expression profiles in SED-SO, SED-CS and VWR-CS groups; each mRNA normalized expression value has been log2 transformed and centered on the median value; expression values lower or higher of the median are shown in blue or red, respectively. B-C: Unidirectional transcriptomic effects of CS in SO rats and of VWR in CS rats had no overlap (B), whereas the corresponding oppositely directed changes show a significant number of overlapping DEG (C). D: Functions of upregulated and downregulated DEG affected by CS in SO rats and by VWR in CS rats; the number of genes in each category is indicated, the heatmap shows *P*_*adj*_. *N*.*S*. - nonsignificant (all results of enrichment analysis are presented in Supplementary Table S1 sheets 2–5)

The results of functional enrichment analyses are presented in Supplementary Table S1 (sheets 2-5); statistically significant GO term, *P*_*adj*_ < 0.05) functional categories are shown in Fig. 3D. Functional enrichment analysis revealed that DEG upregulated in the SED-CS vs. SED-SO (18 mRNAs) were associated with the extracellular region and encoded extracellular matrix structural proteins and enzymes involved in its degradation, as well as secreted growth factors and signaling molecules; this GO term was not changed by prior VWR (Supplementary Table S1 sheet 2, Fig. 3D). Along with that, the mRNAs, that were unchanged in SED-CS vs. SED-SO but downregulated in the VWR-CS vs. SED-CS (3 mRNAs) fell into the category of “single-stranded DNA helicase activity”, which includes genes involved in the control of DNA replication, unwinding and repair, i.e. cell proliferation (Supplementary Table S1 sheet 3, Fig. 3D).

DEG downregulated in the SED-CS vs. SED-SO (9 mRNAs) encoded the components of the actin cytoskeleton (GO term “Z disc”) and sarcoplasmic reticulum proteins (4 mRNAs); these gene functional categories were generally upregulated in the VWR-CS vs. SED-CS (7 mRNAs and 4 mRNAs, respectively) (Supplementary Table S1 sheets 4-5, Fig. 3D).

Since several genes, including those with high TPM and fold change values, were not annotated during the enrichment analysis, we additionally carried out manual data curation, to assign all DEG to specific functional groups: Extracellular Matrix, Extracellular Ligands, Proliferation, Cytoskeleton and Motor Proteins, Sarcoplasmic Reticulum Proteins, Ion Channels and Transporters, Receptors and Signaling, Metabolism and Protein Turnover, Kinases and Phosphatases, Transcription Regulators, and Unknown (Supplementary Table S1, sheet 6). A detailed analysis of the functional enrichment categories and manually assigned functional gene groups is provided in the Discussion (Section 4.2).

### 3.3. Responses of middle cerebral artery in vitro

As in the first series of experiments, the body weight of rats in CS and SO groups did not differ either before or 2 days after the surgery: 354 ± 43 and 347 ± 44 pre-surgery, 348 ± 42 g and 326 ± 45 g before arterial sampling (n = 14 and 14, p > 0.05 for both comparisons, unpaired Student’s t-test).

Normalized inner diameter of MCA also did not differ between CS and SO (Table 2). Bradykinin relaxed MCA preparations to a similar extent in the two groups (Table 2), indicating preserved endothelial function for two days after CS induction. However, the level of basal tone was significantly lower in the CS group compared to the SO group; this difference was observed both before serotonin and before ET-1 application (Table 2).

**Table 2.** Inner diameters, responses to bradykinin-induced relaxation and the levels of basal tone of the middle cerebral arteries in sham-operated (SO) and carotid stenosis (CS) groups of rats.

| Parameter | SO (*n* = 13) | CS (*n* = 14) |
|---|---|---|
| Inner diameter (0.9 d<sub>100</sub>, μm) | 241 ± 25 | 234 ± 33 |
| Response to 0.3 μM bradykinin (% of precontraction) | 22.6 ± 16.0 | 29.5 ± 14.4 |
| Basal tone before CRR to ET-1 (mN/mm) | 1.54 ± 0.33 | 1.21 ± 0.31* |
| Basal tone before CRR to serotonin (mN/mm) | 1.47 ± 0.22 | 1.26 ± 0.28* |

Pooled data for vehicle-incubated segments in each group of rats are presented; one segment from SO group was not included by technical reason. Data are presented as mean ± SD. \* *p* < 0.05 vs. SO (unpaired Student's t-test).

To determine whether observed transcriptomic differences (upregulation of *Ednra* in rats with CS) are associated with functional changes of cerebral arteries, we recorded contractile responses of MCA to ET-1, using serotonin as a reference vasoconstrictor. Contractile responses to ET-1 were significantly enhanced in the CS group compared to SO, with the most pronounced differences observed at higher concentrations (Fig. 4A). Along with that, serotonin induced similar contractile responses in the two groups (Fig. 4B).

**Fig 4.**
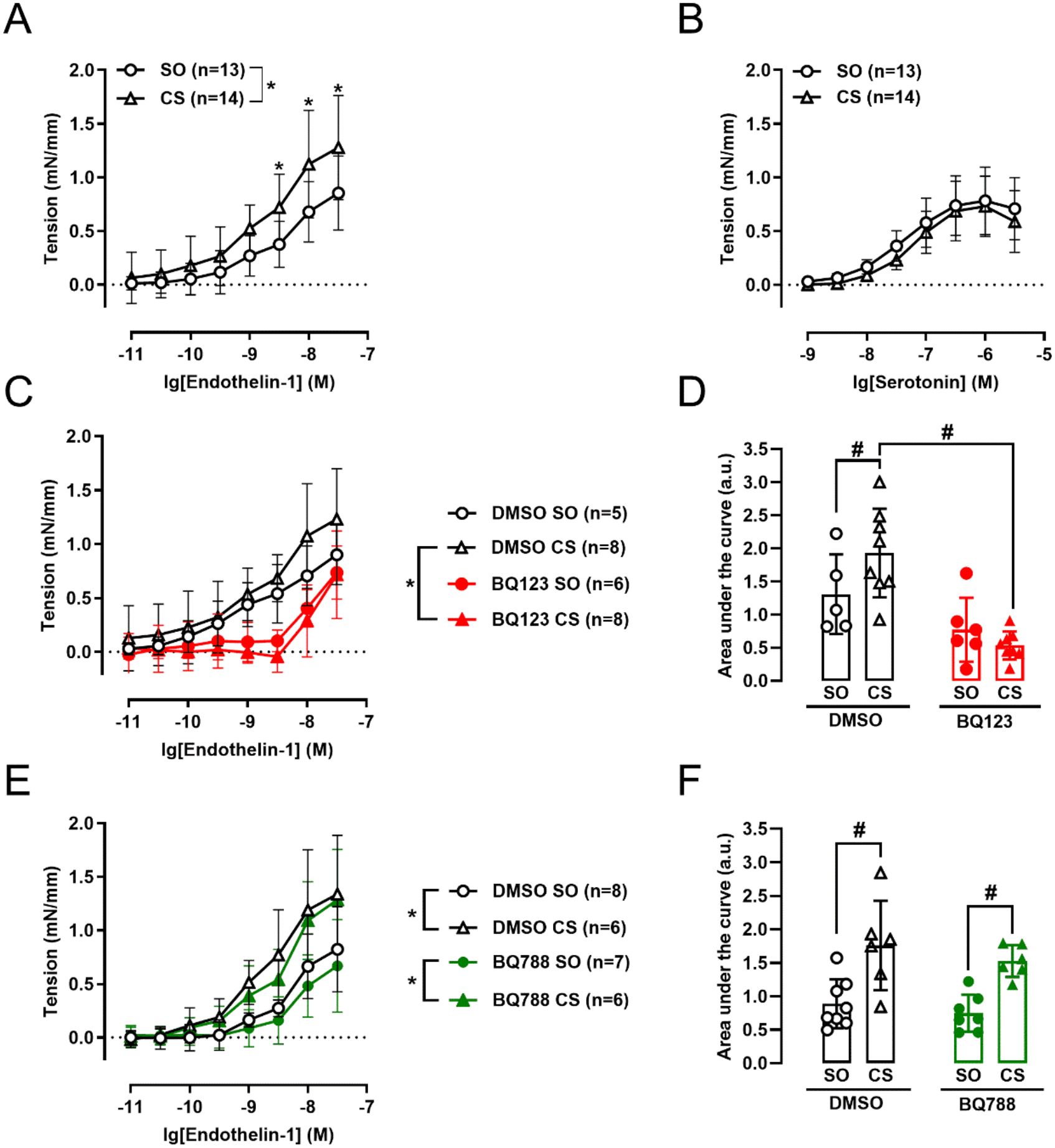
Carotid artery stenosis did not change MCA contractile responses to serotonin but increased contractile responses to endothelin-1 via ET_A_ receptor-dependent mechanism. A – B: Concentration-response relationships to endothelin-1 (A) and serotonin (B) in SO and CS groups (pooled data for DMSO-treated arteries shown in C and E). C-D: Concentration-response relationships to endothelin-1 (C) and the corresponding AUC values (D) obtained after incubation with the ET_A_ receptor antagonist BQ123 (3 µM) or vehicle (DMSO) in SO and CS groups. E – F: Concentration-response relationships to endothelin-1 (E) and the corresponding AUC values (F) obtained after incubation with the ET_B_ receptor antagonist BQ788 (3 µM) or vehicle (DMSO) in SO and CS groups; one segment from BQ788 CS group was excluded as an outlier. Data are presented as mean ± SD; * *p* < 0.05 -two-way repeated-measures ANOVA with Sidak’s post-hoc test; ^#^ *p* < 0.05 two-way ANOVA with Fisher’s LSD post-hoc test; *n* is the number of animals per group. AUC – area under the curve

To explore the mechanism underlying enhanced reactivity to ET-1 in CS, we performed experiments with selective receptor antagonists: BQ123 for ET_A_ receptors and BQ788 for ET_B_ receptors. When comparing CRRs for DMSO-treated SO and CS arteries, responses to ET-1 tended to be higher in BQ123 series (Fig. 4C) and were increased in BQ788 series (Fig. 4E). However, analysis of AUC values showed statistically significant increase in reactivity to ET-1 in CS compared to SO in both experimental series (Fig. 4D, F). When comparing responses to ET-1 for BQ123-treated and vehicle-treated arteries, ET-1-induced contraction decreased in the CS group, but not in the SO group (Fig. 4C, D). Notably, BQ123 abolished the differences between SO and CS groups (Fig. 4D), indicating that enhanced reactivity to ET-1 in CS is mediated by ET_A_ receptors. In contrast, ET_B_ receptor blockade did not significantly affect ET-1-induced contractions in either group, as assessed by the analyses of CRRs (Fig. 4E) and AUC values (Fig. 4F). Taken together, these findings demonstrate that the enhanced contractile MCA responses to ET-1 in CS are mediated by ET_A_ receptors, but not ET_B_ receptors, which is consistent with the transcriptomic data on increased *Ednra* expression.

## 4. Discussion

Here we report a novel finding that prior physical exercise ameliorated transcriptomic alterations in rat cerebral arteries. We believe that these results may explain the mechanisms of VWR-induced protection of CBF autoregulation in rats with bilateral stenosis of carotid arteries as shown in our recently published study [15].

### 4.1. VWR and carotid artery stenosis do not induce gross systemic effects

Similar to our previous data [14,15], neither 4-week VWR nor 2-day CS changed body weight of the rat. Biochemical serum parameters were also unchanged under these conditions. Notably, CS does not induce such a significant reduction in cerebral blood perfusion, which is typically observed after complete occlusion of carotid arteries [46] and can be followed by systemic metabolic disturbances [47,48]. Notably, rats may experience a decrease in blood triglycerides with longer and more intense running than in the present study [37]. The absence of pronounced systemic metabolic alterations rules out their influence on transcriptomic and functional characteristics of cerebral arteries.

We used a voluntary exercise regimen that is not associated with stressing the rats, as is indicated by unchanged adrenal weight and blood concentration of corticosterone [37,49]. It was shown that voluntary wheel training for several weeks before carotid artery occlusion ameliorated memory impairment and anxiety-like behavior in rats, which was associated with preservation of neurotransmitter exchange [29–32]. Neuroprotective effects of VWR may be in part due to an increase in the BDNF production [49] and/or suppression of oxidative stress development in ischemic brain [15]. Our present study pointed to a link between VWR-induced neuroprotection and changes in the cerebral vasculature. Importantly, rat running activity in our study (about 1 km per day) was similar to the reported previously [29–32].

### 4.2. Prior VWR ameliorated transcriptomic effects of CS in cerebral arteries

Bilateral CS induced a pronounced transcriptomic change in the cerebral arteries of sedentary rats. SED-CS as compared to the SED-SO formed an isolated cluster in the PCA plot and exhibited 126 DEG (Fig. 2A, C). notably, only a few studies addressed gene expression in vasculature in ischemic brain using the models of several-week carotid artery stenosis [50] or focal ischemia-reperfusion [51]. In these studies, cell-type specific responses were explored in microvessels using single-cell RNA-seq [50] or spatial transcriptomics [51]. As far as we know, our study is the first to explore transcriptomic changes in larger pial arteries (MCA) by bulk RNA-sequencing after isolating them from the brain. This allowed us to characterize CS-induced changes in the proximal section of the arterial bed, which control up to half of the total cerebrovascular resistance [35,36]. Although we could not clearly attribute the observed changes to a specific cell type, due to the transcriptomic differences between endothelial and smooth muscle cells, we can in some cases discuss changes predominantly in one cell type.

To the best of our knowledge, the effect of prior exercise on the vascular transcriptome in CS has not been previously studied. However, bulk RNA sequencing demonstrated that 3 weeks of prior treadmill exercise reduced the number of genes that alter expression in cerebral cortex 24 h after MCA occlusion/reperfusion by 4-fold [52]. In our study, prior VWR also mitigated vascular transcriptomic changes in CS rats. VWR-CS cluster was close to SED-SO cluster in the PCA plot, and only one DEG was identified between these two groups (Fig. 2A, B). Moreover, DEG expression patterns were similar in the SED-SO and VWR-CS and in both cases differed from that in the SED-CS group (Fig. 3A). VWR prevented the transcriptomic effects of CS, particularly for genes whose expression was reduced in CS. Next, we will analyze the possible functional characteristics of the identified DEG based on the results of GO functional enrichment (Fig. 3D) and additional manual curation into functional groups (Supplementary Table S1, sheet 6).

DEG upregulated in SED-CS vs. SED-SO were enriched in GO term “Extracellular region”, relevant functional groups, according to manual curation, “Extracellular matrix” (20 DEG) and “Extracellular ligands” (12 DEG). “Extracellular region” GO term included genes encoding structural proteins of the extracellular matrix (*Lamb1, Col22a1*), as well as enzymes of its degradation—ADAM/ADAMTS family proteases (*Adamts1, Adamts5, Adamts15, Adam9*) and *Cemip* hyaluronidase. Increased expression of ADAM/ADAMTS points to increased extracellular matrix degradation in arteries of CS rats [53]. Notably, VWR did not prevent these transcriptomic changes.

The “Extracellular matrix” functional group also included smooth muscle cell-abundant integrin α8 (*Itga8*) [54], and its high-affinity ligand nephronectin (*Npnt*) [55], as well as laminin γ2 (*Lamc2*), which were not enriched in the corresponding GO term. These alterations point to disrupted interaction of SMCs with the extracellular matrix. In addition, it was recently shown that decreased integrin α8 expression in pericytes in murine model of ischemic stroke resulted in reduced pericyte coverage on microvasculature, increased blood brain barrier permeability and aggravated neurological deficit [56]. Also, carotid stenosis was associated with decreased expression of the fibulin 7 gene (*Fbln7*), which may promote the transition of arterial SMC from a contractile to a synthetic phenotype and thereby potentiate vessel remodeling [57]. VWR ameliorated these changes: the VWR-CS group, compared to the SED-CS group, had higher expression levels of the *Npnt, Lamc2, Fbln7*, and *Itga8*. This is consistent with data showing that three weeks of treadmill pre-exercise reversed stroke-induced reduction in microvascular integrin expression, thereby alleviating brain infarction size and brain edema [58].

The *Pi15* gene deserves special attention, since its expression was most considerably increased in CS (more than 8-fold). According to the literature, *Pi15* may be involved in maintaining the integrity of the internal elastic lamina in the wall of peripheral arteries [59]. If so, an increase in *Pi15* expression during CS may be a compensatory mechanism limiting the effects of ADAMTS proteases. On the other hand, by interacting with TGF-β1, PI15 can potentiate fibrogenesis [60]. Interestingly, VWR ameliorated CS-induced increase in *Pi15* expression. Obviously, the role of *Pi15* in cerebral arteries during chronic cerebral hypoperfusion requires further study.

The functional group “Extracellular ligands” included genes encoding secreted growth factors, cytokines, and signaling molecules, such as *Edn1, Pgf, Grem2, Hgf, Npw, Igfbp4, Crispld2*, and manually curated *Il17b*. In arteries of CS rats, increased expression of *Hgf, Pgf*, and *Edn1* can indicate activation of angiogenesis [61–63]. Decreased *Il17b* expression may also reflect activated angiogenesis, since it is rather an antiangiogenic factor [64]. It should be, however, noted that aberrant angiogenesis which occurs in brain disorders can contribute to the pathogenesis of stroke and neurodegeneration [65]. For example, aberrant angiogenesis may result from the action of the placental growth factor (*Pgf*) via the VEGFR-1 [62]. Therefore, preventing changes in *Edn1, Pgf*, and *Il17b* expression by prior VWR may be one of the neuroprotective mechanisms of physical exercise.

A decrease of aberrant angiogenesis suggests suppressed proliferative processes. Indeed, DEG downregulated in VWR-CS compared to SED-CS were enriched in the “Single-stranded DNA helicase activity” GO term. VWR decreased the expression of all DEG in the “Proliferation” functional group (8 DEG). Some of these DEG were upregulated in SED-CS vs. SED-SO (*Rad51, Ncaph, Bub1*), and some demonstrated a unique downregulation only in the VWR-CS vs. SED-CS group (*Mcm3, Mcm5, Top2a, Cdca3*). VWR-induced downregulation of proliferative genes may limit pathological angiogenesis in the brain. In addition, it may prevent the switch of SMC phenotype from contractile to synthetic, similar to a decrease in proliferation and an increase in SMC contractility in coronary arterioles of exercised aged rats [66].

The group of DEG downregulated in SED-CS vs. SED-SO but upregulated in VWR-CS vs. SED-CS was enriched in GO terms related to the organization of SMC cytoskeleton/contractile apparatus, as well as to the functioning of the sarcoplasmic reticulum (SPR). Then, by manual curation, we formed two functional groups: “Cytoskeleton and motor proteins” (*Synpo2l, Palld, and Pdlim3* from the respective GO term, as well as *Sorbs2, Kiaa1671, Myl1, Lrrc39*, and *Abra*, which we annotated manually, a total of 16 DEG) and “Sarcoplasmic reticulum proteins” (*Casq1, Casq2, Hrc, Dhrs7c -* 5 DEG, all included in the GO term).

First, these changes suggest disorganization of the SMC cytoskeleton. Together with reduced expression of *Itga8* and *Lamc2*, this may impair SMC mechanotransduction, since integrins transmit mechanical force from the extracellular matrix to the actin cytoskeleton and trigger intracellular signaling to the contractile apparatus [67,68]. Physical exercise prevented cytoskeleton impairment: in the VWR-CS group, expression of the cytoskeletal proteins *Sorbs2, Kiaa1671, Pdlim3, Palld, Myl1, Lrrc39, Abra*, and *Synpo2l* was higher than in the SED-CS group.

The functional group “Sarcoplasmic Reticulum Proteins” included calsequestrins (*Casq1* and *Casq2*), the key Ca^2+^-binding proteins in muscle cell SPR [69,70], HRC which is also important for SPR Ca^2+^ buffering and, additionally, can regulate Ca^2+^ uptake and release [71], and DHRS7C, one more Ca^2+^-homeostatic protein of muscle cells [72]. Thus, downregulation of *Casq1, Casq2, Hrc* and *Dhrs7c* can lead to disruption of Ca^2+^ sequestration/release from the intracellular stores. In VWR-CS, all the above-mentioned DEG were upregulated compared to SED-CS, which may support the ability of SMCs to regulate their tone. Of note, SPR plays an important role in myogenic tone setting of cerebral arteries, especially at lower levels of transmural pressure [73].

In addition to GO-enriched categories, several functional groups of DEG were manually curated. For example, in the “Ion Channels and Transporters” group (11 DEG), upregulation of *Kcnk3, Abcb4, Slc39a14, Stom*, and downregulation of *Slc6a8, Atp1b1, Kcna5, Flvcr2, Slc38a11* were identified. At least two of these DEG may be involved in cerebrovascular tone control. Potassium leakage current through TASK-1 channel encoded by *Kcnk3* gene would be protective in brain ischemia [74]. Contrarily, a decrease in *Atp1b1* would decrease Na,K-ATPase activity [75], which correlates with an increase in contractility of cerebral arteries [76]. Prior VWR had no effect on *Kcnk3* expression but normalized the expression of *Atp1b1*.

The analysis of the “Receptors and Signal Transduction” group (32 DEG) pointed to alterations in both vasoconstrictor and vasodilator pathways. Vasoconstriction can be attributed to an increase in the expression of *Edn1/Ednra* and *Pde4b* and a decrease in *Ramp1*, vasodilation - by a decrease in *Npy1r* and an increase in *Adcy3* expression. In addition to genes associated with GPCR pathways, this group also contained genes encoding components of Ras-MAPK signaling (*Rasgef1b*), small GTPases and their regulators (*Rab3a, Rrad, Rnd3*), as well as proteins associated with autophagy (*Atg13*), inflammation (*Il1rap, Ackr3*), and angiogenesis (*Ngfr, Axl*). VWR ameliorated most of the transcriptomic changes: it downregulated *Ngfr* and *Rasgef1b*, which were upregulated by CS and upregulated *Rab3a, Ldlrad3, Atg13, Scara5, Art3, Asb4, Rrad, Asb11, Tmem182, Npy1r* and *Il17b*, which were downregulated by CS.

In the “Kinases and Phosphatases” functional group (9 DEG), CS downregulated *Ppp1r12c*, encoding subunit of myosin light chain phosphatase MBS85 typical of SMCs [77]. This may reflect a reduced contribution of Ca^2+^ sensitization to SMC contractile responses, including the myogenic tone development. Upregulation of *Ppp1r12c* by VWR may contribute to the normalization of the myogenic response.

The “Metabolism and Protein Exchange” group (26 DEG) included the chaperones *Cryab, Hspb*, and *Ttc27*. These DEG were downregulated by CS, which may indicate disrupted proteostasis. VWR eliminated the effect of CS. Finally, of the 6 DEG in the “Transcription Regulators” group, some were upregulated by CS, and some by VWR; there were virtually no overlaps between them.

Thus, CS induces numerous transcriptomic changes in the MCA, which could affect many interconnected processes. Some of these changes are shown in the signaling pathway map designed using KEGG (Supplementary Figure S1). The map illustrates CS-induced changes in genes involved in extracellular matrix formation, angiogenesis, cytoskeletal organization, ion transport across the outer cell membrane, calcium sequestration by SPR, as well as intracellular signaling that can cause either vasoconstriction or vasodilation. Preliminary VWR counteracted most of these changes.

**Supplementary Figure S1.**
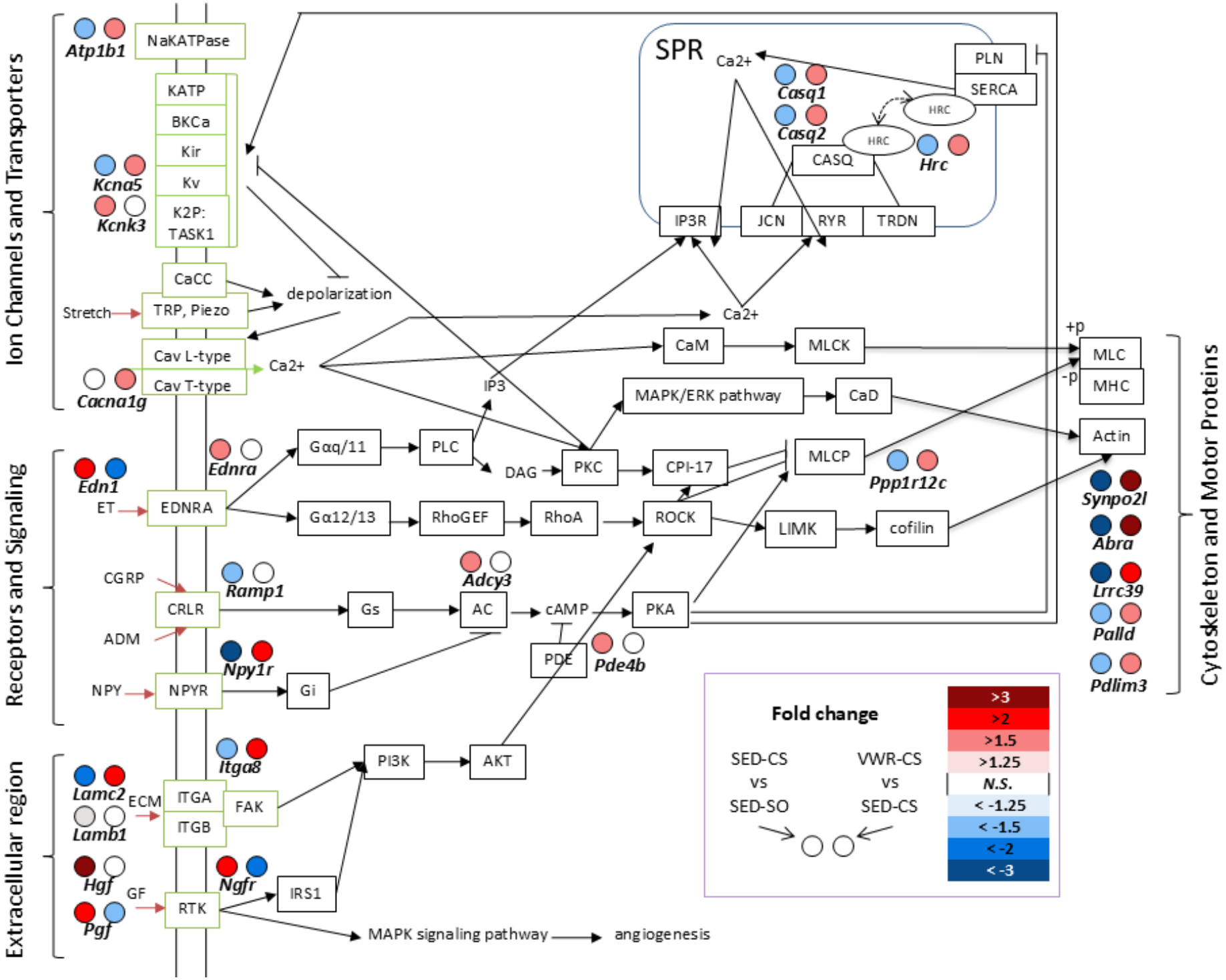
Signaling pathways potentially affected by carotid artery stenosis and voluntary wheel running in rat middle cerebral artery (according to the performed transcriptomic analysis, adapted from KEGG resource). Two circles next to each protein represent the change in expression of the corresponding mRNA in the SED-CS vs. SED-SO (left circle) and in the VWR-CS vs. SED-CS (right circle). The color of the circles shows the magnitude of changes in gene expression (according to the heatmap in the legend); *N*.*S*. non-significant change

### 4.3. The observed transcriptomic effects of CS correlate with alterations in cerebrovascular control

In general, changes in mRNA expression do not necessarily guarantee corresponding changes in protein expression and their role in regulating cerebral vasculature. In this regard, it is important that our transcriptomic data are in good agreement with the effects of CS and VWR on the cerebral arterial tone control observed both *in vivo* and *in vitro*.

First, this concerns the above-discussed ameliorative effect of preliminary VWR on CBF autoregulation in rats with CS [15]. In this study, CS impaired dilation of cerebral arteries with hemorrhage-induced decrease in systemic BP, consequently, CBF also decreased. However, CBF decrease did not occur in pre-exercised CS rats, as in healthy ones [15].

Notably, initial CBF drop just after blood withdrawal in both groups of CS rats (sedentary and pre-exercised) was larger than in healthy rats [15]. Based on literature data, we attributed this to the increase in arterial wall elasticity due to extracellular matrix remodeling [78]. Our present transcriptomic data are in line with this suggestion, since genes encoding ADAM/ADAMTS proteases were upregulated by CS and not affected by VWR.

In healthy rats and pre-exercised rats with CS the initial CBF drop was followed by a gradual CBF rise [15], which can be due to the decrease in myogenic arterial tone due to a decrease in the transmural pressure. However, such CBF rise did not occur in sedentary CS rats, presumably, because of reduced initial myogenic tone level and, therefore, limited reserve of arterial dilation when BP decreases. Indeed, CS was shown to weaken the myogenic tone of isolated middle cerebral arteries [18,79]. In our present study CS downregulated the genes involved in maintenance of SMC contractile phenotype, organization of their cytoskeleton, stretch-dependent extracellular matrix/integrins/cytoskeleton signaling and SPR-dependent control of intracellular Ca^2+^. Notably, the decrease in MCA spontaneous myogenic tone in CS rats is also evident from our present *in vitro* studies. Importantly, physical exercise prevented most of the above-listed transcriptomic changes, pointing to the preserved myogenic activity of cerebral arteries and, therefore, CBF autoregulation [15].

For further functional validation of transcriptomic vascular changes in CS, we studied the role of ET-1 in tone control of isolated MSAs from CS and SO rats. ET-1, a potent vasoconstrictor peptide produced by vascular endothelial cells, has been implicated in a wide range of cardiovascular diseases [80,81]. The content of ET-1 in brain tissue in transient focal ischemia, as well as in global ischemia increased significantly [82,83]. Notably, the beneficial effect of several-week treadmill pre-exercise on neurological status and restoration of CBF in cerebral ischemia/reperfusion model was associated with a decrease in the ET-1 content in blood [34,83] and in brain tissue [83]. In our study, CS also increased ET-1 gene expression in rat cerebral arteries, and VWR ameliorated this effect of CS.

In experiments on isolated MCA, we explored the efficacy and receptor mechanisms of ET-1 action in the MCA of rats with bilateral CS. We showed that two days after CS, the contractile responses of isolated MCA to ET-1 were significantly enhanced compared to controls. Of note, the increased responses to ET-1 in CS were not associated with a larger range of vasoconstriction due to a decrease in basal tone: despite the decreased tone, arterial responses to serotonin in CS rats were not increased. Thus, the increased arterial contractility in CS was specific to ET-1. Our results are supported by literature data on increased constrictor ET-1 effects in MCA after bilateral carotid occlusion [84], as well as in pial arteries [85] and parenchymal arterioles [86] in the transient ischemia/reperfusion model.

The vasoconstrictor effect of ET-1 is primarily mediated by ET_A_ receptors located in smooth muscle cells [80,81]. Our data show that *Ednra* is significantly elevated in MCA of CS rats, while *Ednrb* remains unchanged. Consistent with these transcriptomic changes, the increased MCA responses to ET-1 in our study were mediated exclusively by ET_A_ receptors: the ET_A_ antagonist BQ123 eliminated the difference between the CS and SO groups, while the ET_B_ antagonist BQ788 did not alter MCA responses to ET-1 in either rat group. Interestingly, previous studies using a short-term complete ischemia/reperfusion model found that enhanced ET-1 responses were associated with increased ET_B_ receptor expression in arterial smooth muscle cells [85,86]. Presumably, the mechanisms of increased cerebrovascular reactivity to ET-1 may differ in different models of hypoperfusion: increased *Ednrb* during complete cessation of blood flow followed by reperfusion, but increased *Ednra* expression during prolonged partial carotid stenosis without reperfusion. However, increased endothelin pathway activity, manifested both at the level of ET-1 production and its reception by vascular smooth muscle cells, can be a characteristic feature of various forms of cerebral hypoperfusion.

### 4.4. Potential mechanisms of beneficial effects of VWR in cerebral vasculature

The mechanisms by which physical exercise may alter the cerebral arterial transcriptome may involve the influence of both local hemodynamic factors and systemic regulatory mechanisms [24,87]. Activation of the motor and sensorimotor cortical areas during exercise is accompanied by dilation of parenchymal vessels by a metabolic mechanism and, therefore, can lead to an increase in shear stress on the endothelium of the proximal pial arteries, causing their long-term changes, including a decrease in ET-1 transcription and secretion [80]. In addition, the vascular benefit of exercise may be due to the action of lactate, which can act as both a local mediator of intercellular communication in the brain and a systemic regulator produced by skeletal muscles during contractions [88]. And, certainly, it is worth noting the neuroprotective effect of myokines, primarily irisin [89], which, with repeated systemic administration, can imitate the benefit of physical exercise in chronic cerebral hypoperfusion [90].

## 5. Conclusion

Thus, short-term CS is followed by complex transcriptomic alterations in cerebral arteries, reflecting the processes of extracellular matrix remodeling, calcium homeostasis control, cytoskeletal reorganization, vasoconstriction, and vasodilation. Physical exercise (VWR for 4 weeks) largely prevents CS-induced transcriptomic changes. The observed changes in transcriptome of cerebral arteries correlate well with the alterations in their tone control, including selective augmentation of ET-1 vasoconstrictor effects.

The results obtained explore molecular mechanisms by which chronic cerebral hypoperfusion can affect cerebral vasculature, as well as mechanisms that mediate the protective effects of physical exercise. They evidence the benefit of regular physical activity in patients with ischemic brain disease and point to novel molecular targets of pharmacological prevention and treatment of cerebrovascular disorders.

## DECLARATIONS

### Conflict of interest

The authors have no competing interests to declare for this study.

### Author contributions

AAB, AAD, VSP, and OST contributed to the study conception and design. AAB, AAD, IVK, KAB, MGP, DKG, and OST collected experimental data. AAB, AAD, IVK, PAM, and OST analyzed the data. AAB, AAD, and OST drafted the manuscript. All authors read and approved the final manuscript.

### Funding

This study was funded by the Russian Science Foundation (project N 23-15-00331).

### Data availability

The data supporting these findings are available in the NCBI Gene Expression Omnibus (GEO) under accession number GSE347209 (RNA-seq datasets) and Supplementary Table S1. All other data are available from the corresponding author upon reasonable request.

## Acknowledgments

The authors acknowledge partial support from Lomonosov Moscow State University Program of Development.

## Abbreviations

AUC: area under the curve BP blood pressure
CBF: cerebral blood flow
CRR: concentration-response relationship
CS: carotid stenosis group
DEG: differentially expressed genes
ET-1: endothelin-1
ET_A_: endothelin receptor type A
ET_B_: endothelin receptor type B
FC: Fold Change
GO: Gene Ontology
MCA: middle cerebral artery
PCA: principal component analysis
SED-CS: sedentary carotid stenosis group
SED-SO: sedentary sham operated group
SMC: smooth muscle cell
SO: sham-operated group
SPR: sarcoplasmic reticulum
TPM: Transcripts Per Million
VWR: voluntary wheel running
VWR-CS: the group in which CS modeling was performed after VWR

## Notes

### Competing Interest Statement

The authors have declared no competing interest.

